# Complete *Wolbachia* genome recovery from whole insects by enrichment-mode adaptive sampling

**DOI:** 10.64898/2026.12.17.774737

**Authors:** Wei-Kang Huang, Cheng-Hao Yang, Hui Chung, Yen-Chen Lee, Yung-Chieh Wu, Yen-Tong Chen, Mei-Hsiu Wan, Wen-Sheng Yeh, Guan-Yi Lin, Yun-Hsueh Chen, Yu-Ping Hong, Tsung-Hua Wu, Jian-Chiuan Li, Wei-Liang Liu, Chun-Hong Chen, Ying-Tsong Chen

## Abstract

Complete genomes of obligate intracellular endosymbionts are difficult to recover directly from host material because bacterial DNA is scarce and repetitive regions complicate assembly. We combined enrichment-mode Oxford Nanopore adaptive sampling with long-read assembly to recover *Wolbachia* chromosomes from transinfected *Aedes aegypti* carrying *w*AlbB-Tw-Kao and naturally infected *Cadra cautella* carrying *w*CauB-sol. In a matched split-flow-cell comparison, adaptive sampling increased the *Wolbachia* proportion of sequenced bases from 0.56% to 83.7% among reads ≥1 kb and produced approximately three times as many target bases as shotgun sequencing. Simulations and experimental read subsampling highlighted the complementary benefits of adaptive sampling and long reads: improved target recovery at low abundance and greater assembly contiguity at limited sequencing depth. Dedicated adaptive-sampling runs using one MinION flow cell per genome yielded circular chromosomes of 1.55 and 1.84 Mb, respectively, after read-supported repeat resolution. Despite high sequence identity in aligned regions, both chromosomes exhibited structural rearrangements and contained sequences absent from the corresponding reference genomes used for adaptive sampling, accounting for 3.70% and 10.46% of their respective chromosome lengths. In Tw-Kao, recovered reference-absent sequence included part of a WO prophage. Long DNA molecules accepted in reference-matching regions provided substantial coverage of adjacent reference-absent sequences, despite reduced local targeting efficiency. These results demonstrate that adaptive sampling using related reference genomes can recover complete *Wolbachia* chromosomes from both transinfected and naturally infected hosts, including variable regions absent from the references.

**Importance:** *Wolbachia* bacteria live inside host cells, influence insect reproduction and are used in mosquito-borne disease control. Complete genome sequences are valuable for understanding their biology, yet host DNA dominates sequencing output and repetitive regions interrupt assembly. We recovered complete circular *Wolbachia* chromosomes directly from DNA extracted from whole mosquitoes and moths using nanopore adaptive sampling and long-read assembly, without prior isolation or purification of the symbionts. The approach worked in both an artificially transinfected mosquito line and a naturally infected moth colony, recovering regions absent from the corresponding published genomes. Long molecules could be retained through matching sequence and then read into adjacent regions missing from the reference. This provides a practical route to characterizing intracellular symbiont genomes, including variable regions that would be overlooked by examining only sequence shared with a published reference.

## Introduction

Long-read sequencing has greatly advanced microbial genomics by enabling highly contiguous and even complete assemblies from shotgun data. Recovering genomes from host-associated and intracellular microbes remains challenging, particularly for those that cannot be cultivated independently, because microbial DNA in host material is often present at very low abundance. Consequently, conventional shotgun sequencing requires substantially greater sequencing depth to obtain sufficient coverage of these low-abundance microbial genomes. *Wolbachia*, a genus of obligate intracellular α-proteobacteria infecting a wide range of arthropods and some nematodes, exemplifies these challenges (1). These symbionts influence host reproduction, physiology and immunity, and are increasingly used in mosquito-borne disease control (2, 3). Current recovery methods consume substantial sequencing capacity on host DNA or require additional cultivation and sample-processing steps (4, 5, 6, 7, 8). Genes involved in cytoplasmic incompatibility (CI) are associated with WO prophages, whose structural variability makes their characterization important for understanding differences in gene content among strains (9). *Wolbachia* genomes also contain repetitive gene families and insertion sequences associated with genomic rearrangements (10, 11). A method capable of selectively enriching bacterial sequences from whole-insect DNA could facilitate symbiont genome recovery without prior isolation.

Our study initially focused on the *Aedes aegypti* Tw-Kao line, established by embryonic microinjection of *wAlbB* originating from wild *Ae. albopictus* collected in Kaohsiung, Taiwan. The introduced *Wolbachia* strain, wAlbB-Tw-Kao, is hereafter referred to as Tw-Kao. Previous work demonstrated stable maternal transmission, complete cytoplasmic incompatibility, and reduced dengue and Zika virus titers, supporting its potential for mosquito-borne disease control (12). Preliminary genome sequencing supported the identification of the introduced symbiont as wAlbB but also revealed differences from a published wAlbB reference genome.

Adaptive sampling (AS), first described as Read Until (13), is a software-defined targeting feature in Oxford Nanopore sequencing (14). As each DNA strand begins to pass through the nanopore, the signal from its first few hundred bases is basecalled and the resulting sequence is aligned against a reference. The system then decides in real time whether to continue sequencing the strand or eject it. Selectivity is therefore achieved through software configuration rather than through targeted amplification or specialized library preparation.

Adaptive sampling can be configured to deplete molecules matching a reference or to enrich for them. Host-targeted depletion has recovered mitochondrial and intracellular symbiont genomes from whole aphids, although recovery was less successful for symbionts present at low abundance (15). Enrichment mode has been applied to human repeat expansions (16), pathogen detection in tick microbiomes (17), and *Plasmodium falciparum* sequencing directly from blood (18). Although the two modes performed comparably in a fish–bacterium symbiosis (19), we chose *Wolbachia*-targeted enrichment. Given the widespread occurrence of lateral gene transfer from *Wolbachia* to host genomes (20), host-targeted depletion could inadvertently reject bacterial DNA molecules that share sequences with the host genome.

To explore the applicability of this approach beyond the transinfected mosquito line, we also examined *w*CauB-sol from naturally infected almond moths (*Cadra cautella*) maintained as a feeder colony. Together, these two systems allowed us to evaluate enrichment-mode adaptive sampling across distinct *Wolbachia* strains and insect hosts.

Although adaptive sampling can increase the recovery of target DNA, enrichment alone does not guarantee successful genome assembly. Target abundance in the original sample influences the relative benefit of enrichment, while DNA molecule length and sequencing depth affect assembly contiguity. In addition, adaptive sampling relies on a targeting reference that may differ from the genome being sequenced. Such differences may include genome rearrangements or sequences absent from the reference, potentially affecting read selection and genome recovery. The potential underrepresentation of reference-divergent sequences during adaptive sampling has been predicted (19), but the extent of this effect remains poorly characterized. Understanding how these factors influence genome recovery is important for assessing the utility of adaptive sampling in obtaining complete *Wolbachia* genomes.

Here, we evaluated enrichment-mode adaptive sampling for recovering complete *Wolbachia* genomes directly from whole-insect DNA using two distinct host–symbiont systems. A matched split-flow-cell experiment compared adaptive sampling with conventional shotgun sequencing, while simulations and experimental read subsampling examined how target abundance, read length, and sequencing depth affect genome recovery. We recovered complete circular *Wolbachia* chromosomes from both systems, including genomic regions absent from the published references used for adaptive sampling. Further analysis revealed how long DNA molecules accepted in reference-matching regions enabled the recovery of adjacent reference-absent sequences. Together, these findings establish enrichment-mode adaptive sampling as a practical approach for recovering complete intracellular symbiont genomes from host material and provide insights into the sequencing and reference-related factors that influence genome recovery.

## Results

### Results 1 Adaptive sampling enriches *Wolbachia* DNA

To compare adaptive sampling with conventional shotgun sequencing, we extracted genomic DNA directly from whole adult *Aedes aegypti* mosquitoes of the Tw-Kao line. A Nanopore ligation library was prepared from the extracted DNA. We selected the published complete wAlbB genome (CP031221.1), obtained from an *Ae. albopictus*-derived Aa23 cell line (5), as the reference for adaptive sampling. Half of the channels on a single R10.4.1 flow cell were configured for adaptive sampling, while the remaining channels performed conventional shotgun sequencing. A pronounced peak of short reads was observed in the adaptive-sampling channels but not in the shotgun channels (Figure 1A, B). This peak resulted from the early rejection of non-target DNA molecules during adaptive sampling.

**Figure 1.**
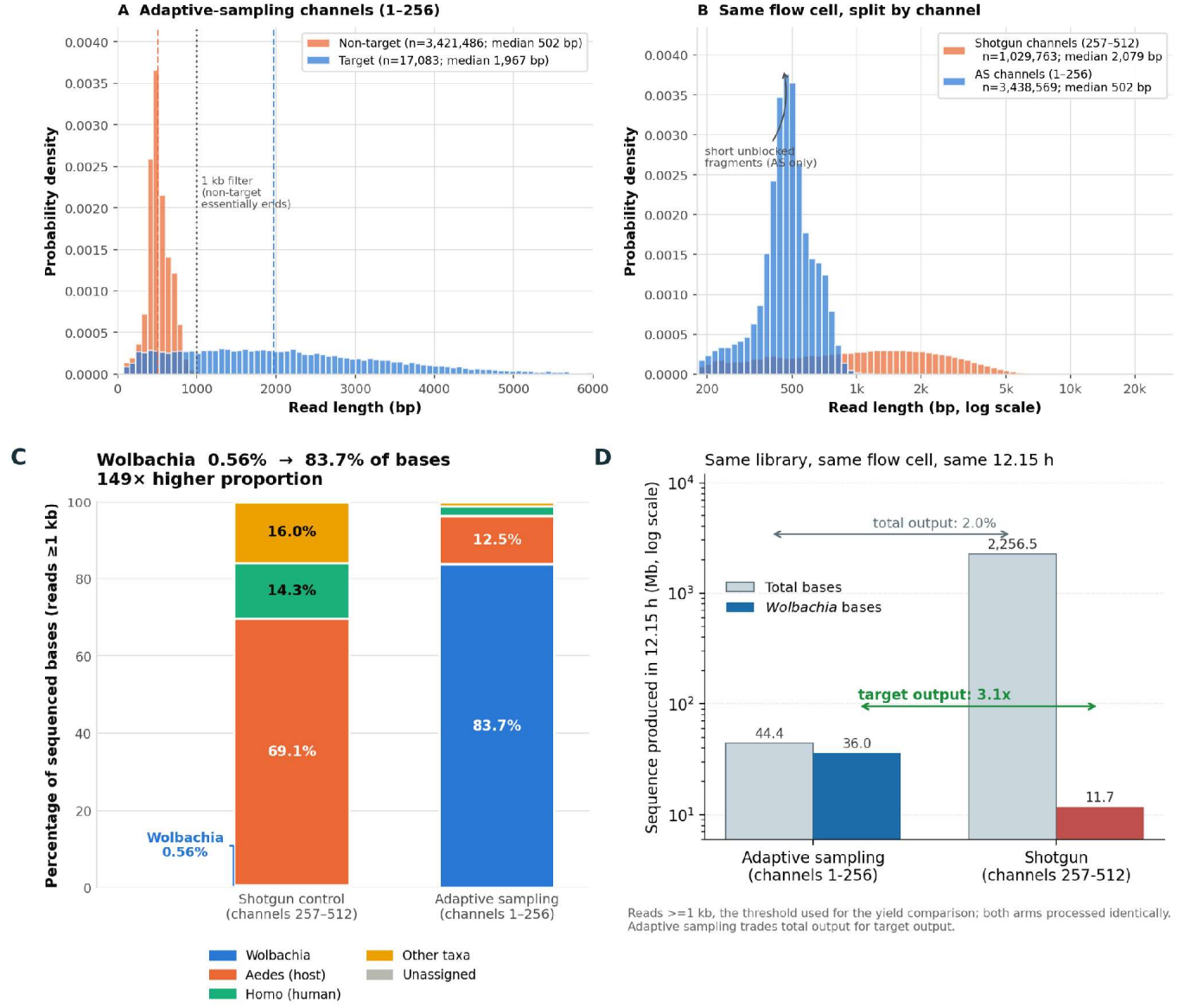
Adaptive sampling changes the composition of the output. **(A)** Reads from the adaptive-sampling channels, separated into the target and non-target groups used in the read-length plot. Non-target reads have a median length of 502 bp and are largely removed by a 1 kb filter, whereas target reads have a median length of 1,967 bp. These target-assignment groups are distinct from the recorded accept/reject decisions analyzed in Results 5. Target assignment in this panel used alignment to CP031221.1, so the number of target reads differs from the number of reads overlapping the completed chromosome in Table S7. **(B)** The same flow cell split by channel. The shotgun channels, prepared from the same DNA, have a median read length of 2,079 bp and no comparable short-read peak, so the short fraction is a consequence of unblocking rather than of the library. (C) Taxonomic assignments for reads ≥1 kb, expressed as percentages of bases, based on Kraken2 classification with host assignments supplemented by alignment of unclassified reads to AaegL5.0. Classification included all qualifying reads from each arm: 2,256.5 Mb from shotgun sequencing and 44.4 Mb from adaptive sampling. *Wolbachia* accounted for 0.56% and 83.7% of bases, respectively. Because the standard database does not include *Aedes* genomes, some mosquito reads may have been assigned to *Homo*. **(D)** Sequence produced by each arm over the same 12.15 h, on a log scale. The adaptive-sampling arm produced 44.4 Mb in total against 2,256.5 Mb from the shotgun arm, 2.0% as much, but 36.0 Mb of *Wolbachia* against 11.7 Mb, 3.1 times as much. Reads ≥1 kb; both arms processed identically. *Wolbachia yield in this panel is the summed length of reads assigned to the completed Tw-Kao chromosome by primary alignment at MAPQ ≥20. Panel C reports Kraken2-based composition with supplementary host assignment, so its percentages are not interchangeable with these alignment-based yields*.

Reads were assigned to adaptive sampling or shotgun sequencing according to their originating channels. Although real-time adaptive sampling decisions used FAST basecalling, all reads were subsequently re-basecalled using Dorado with a super-high-accuracy (SUP) model for downstream analyses. To reduce the contribution of short reads generated by the rejection of non-target molecules, reads from both sequencing conditions were filtered to ≥1 kb before Kraken2 classification. In shotgun sequencing, *Aedes* and *Wolbachia* accounted for 69.1% and 0.56% of sequenced bases, respectively. With adaptive sampling, the proportion of *Wolbachia* bases increased to 83.7%, representing a 149-fold enrichment (Figure 1C). This high enrichment factor largely reflects the removal of short rejected reads by length filtering; without filtering, the enrichment was approximately fourfold (Supplementary Results SR3; Figure S1). Over the same 12.15-h sequencing period, adaptive sampling yielded approximately three times as many *Wolbachia* bases as conventional shotgun sequencing, despite yielding only 2.0% as many total bases after filtering (Figure 1D).

### Results 2 Effects of target abundance, read length, and sequencing depth on genome recovery

To evaluate the effect of target abundance on genome recovery, we used the split-flow-cell data to model adaptive sampling and shotgun sequencing across a range of *Wolbachia* abundances (0.1– 5%). Read pools generated under each condition were assembled, and genome recovery was evaluated against a preliminary two-contig assembly of Tw-Kao. Adaptive sampling enabled the recovery of a larger fraction of the genome at low target abundance, whereas the difference between the two approaches diminished as abundance increased. At abundances below 0.5%, the modeled shotgun read pools yielded no *Wolbachia* contigs (Figure 2A).

**Figure 2.**
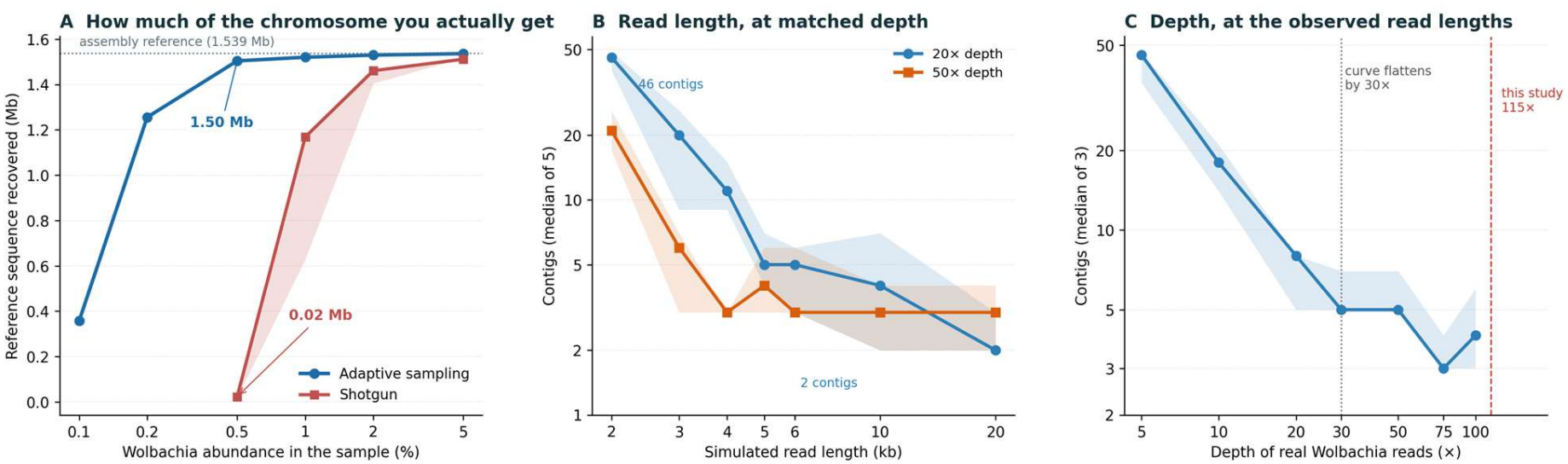
Effects of target abundance, read length and depth on genome recovery. **(A)** Modeled recovery of the 1,539,002 bp assembly reference by adaptive sampling and shotgun sequencing across target abundances. Target quantities were expressed on a whole-flow-cell basis using reads ≥5 kb. The shaded band spans estimates from two shotgun conditions: one matching the intended host-to-target ratio and the other matching the intended target depth. Each shotgun condition used a single random seed without replicates. No shotgun points are shown below 0.5% abundance, where no *Wolbachia* contigs were assembled. (B) Assembly contig counts for simulated reads of different mean lengths at 20× and 50× target depth. Reads were generated from the two initial linear *Wolbachia* contigs. Points show medians of five replicates, and shading indicates their range. At mean read lengths of 5 kb or more, contig counts at the two depths overlapped within these ranges. (C) Assembly contig counts across target depths obtained by subsampling experimental *Wolbachia* reads already filtered to ≥5 kb. Points show medians of three replicates. Above 30×, contig counts (three to five) fell within the replicate range. The dashed line marks the original 115× pileup-depth benchmark used for this analysis; this benchmark includes deletions and differs from the aligned-base depth reported in Table S1.

Beyond target abundance, we examined how read length and sequencing depth influenced genome assembly from adaptive-sampling data. To assess the effect of read length independently of sequencing depth, we simulated reads of different mean lengths and assembled them at matched depths. Longer reads produced more contiguous assemblies, whereas increasing sequencing depth only partly compensated for shorter reads (Figure 2B). We then evaluated the effect of sequencing depth by subsampling experimental *Wolbachia* reads obtained through adaptive sampling.

Assembly contiguity improved up to approximately 30× target depth, with little further improvement at higher depths (Figure 2C). A separate analysis of minimum read-length thresholds showed that filtering reads to ≥5 kb substantially reduced host background while retaining approximately 111× *Wolbachia* coverage. Assembly of the retained reads yielded two *Wolbachia* contigs (Table S5).

### Results 3 Complete assembly and structural features of the Tw-Kao chromosome

Using data from a dedicated adaptive-sampling run, we reconstructed the Tw-Kao chromosome from 501 Mb of reads retained after ≥5 kb filtering and adapter/barcode trimming (Table S1). The initial Flye assembly yielded two *Wolbachia* contigs rather than a complete circular chromosome. Their arrangement was determined using the assembly graph and supporting read evidence (Table S2).

The initial assembly was interrupted by a repeated region, designated R, of which some portions were represented in both contigs and others were collapsed into a single copy. Read depth supported the presence of two genomic copies of R. The copies differed primarily by a 1,203 bp segment present in one copy but absent from the other, with both configurations supported by sequencing reads. This difference allowed Flye to distinguish the copies over part of R, while the remaining sequence was collapsed into a single representation. Together, the assembly graph, repeat depth, and junction evidence supported a circular chromosome arrangement in which the unique portions of the two contigs were separated by two copies of R (Figure S3; Table S2). This arrangement was reconstructed from the sequencing data independently of the targeting reference CP031221.1.

Resolving the repeat structure yielded a circular chromosome of 1,547,005 bp (Figure 3A). BUSCO analysis recovered 99.5% of the expected markers as complete, with none fragmented. PGAP annotation identified 1,396 protein-coding genes, 85 pseudogenes, 34 tRNAs, three rRNAs, and one tmRNA.

**Figure 3.**
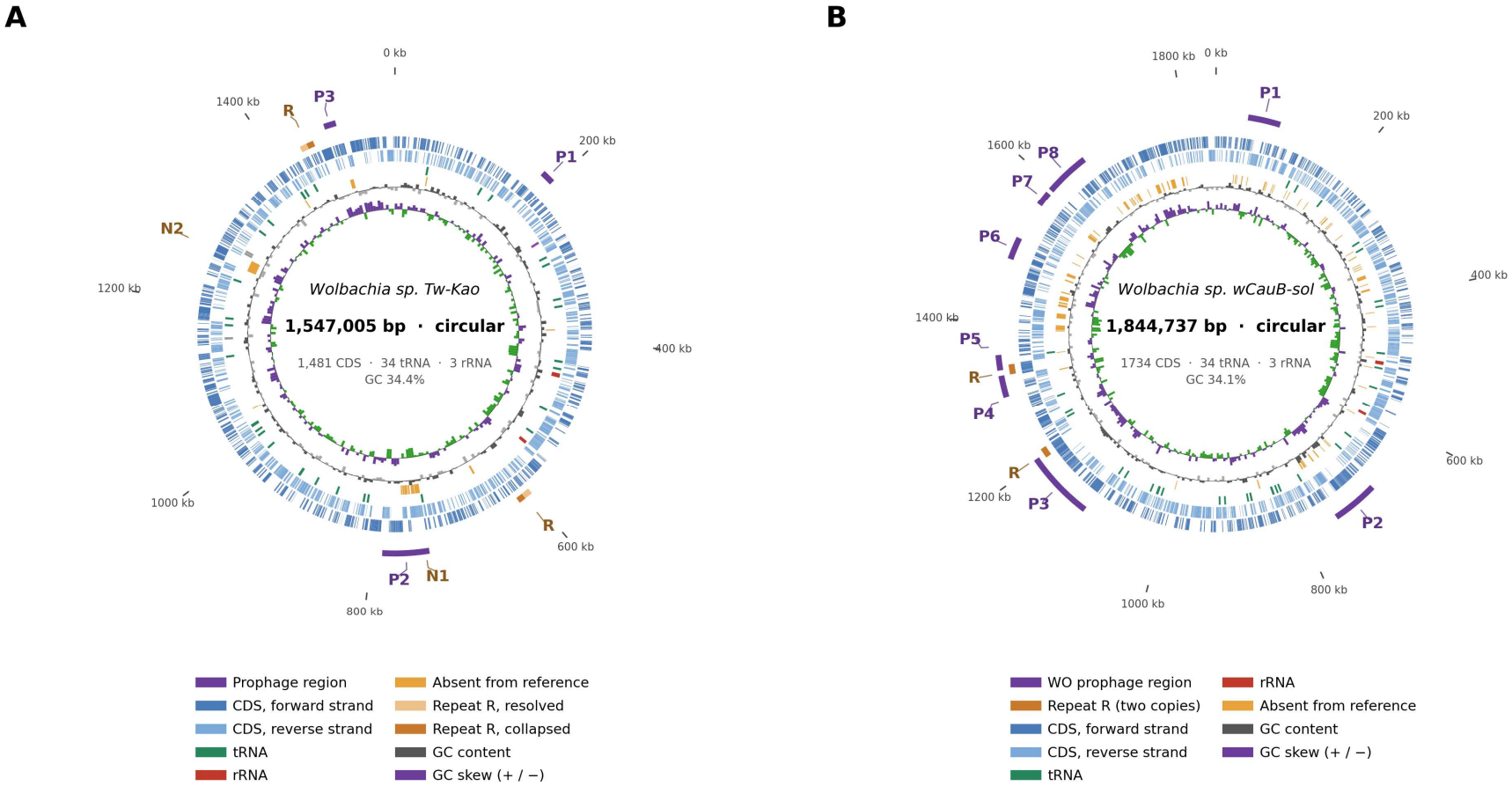
The two completed chromosomes. **(A)** *Wolbachia* sp. Tw-Kao, 1,547,005 bp. Rings from the outside in: the three prophage regions (P1–P3); the two copies of the repeat R, each divided into the portion the assembler resolved (light) and the portion it collapsed (dark); coding sequences on the forward strand; coding sequences on the reverse strand; tRNA (green) and rRNA (red) genes; segments absent from the *w*AlbB reference CP031221.1, with the two largest labeled N1 and N2; GC content relative to the genome mean (34.4%); and GC skew [(G−C)/(G+C)] in 5 kb windows. Position 1 is the start codon of *dnaA*. The central CDS count includes pseudogenes and counts each split CDS once. **(B)** *w*CauB-sol, 1,844,737 bp. Drawn using the same conventions as (A). Rings from the outside in: the eight WO prophage regions (P1–P8); the two copies of the repeat R, shown at their positions in the finished sequence; coding sequences on the forward strand; coding sequences on the reverse strand; tRNA (green) and rRNA (red) genes; reference-absent intervals of at least 1 kb defined as gaps in the merged many-to-many alignment to AP028949.1; GC content as a deviation from the genome mean (34.1%); and GC skew, (G-C)/(G+C), in 5 kb windows. Position 1 is the start codon of *dnaA*. Coding sequences were called with Prodigal and tRNAs with ARAGORN; the three rRNA genes were located by alignment of the corresponding genes of the Tw-Kao chromosome.

Comparison with the targeting reference CP031221.1 showed that the completed chromosome covered 99.93% of the reference, with 99.93% nucleotide identity across one-to-one alignments. It also contained 57,217 bp absent from that reference, accounting for 3.70% of the assembled chromosome. Thus, adaptive sampling recovered not only nearly all of the reference sequence but also additional sequences specific to Tw-Kao relative to this reference.

Comparison of the two chromosomes revealed extensive collinearity interrupted by a 118,326 bp inversion and several smaller rearrangements (Figure 4A). The two copies of R were separated by 696,665 bp and had the same orientation in Tw-Kao, whereas their counterparts in CP031221.1 were 2,848 bp apart and oppositely oriented. One inversion boundary lay near repeat R at the chromosome closure, whereas the other lay within a single Flye contig. Both boundaries were supported by long reads (Supplementary Results SR2; Figure S4).

**Figure 4.**
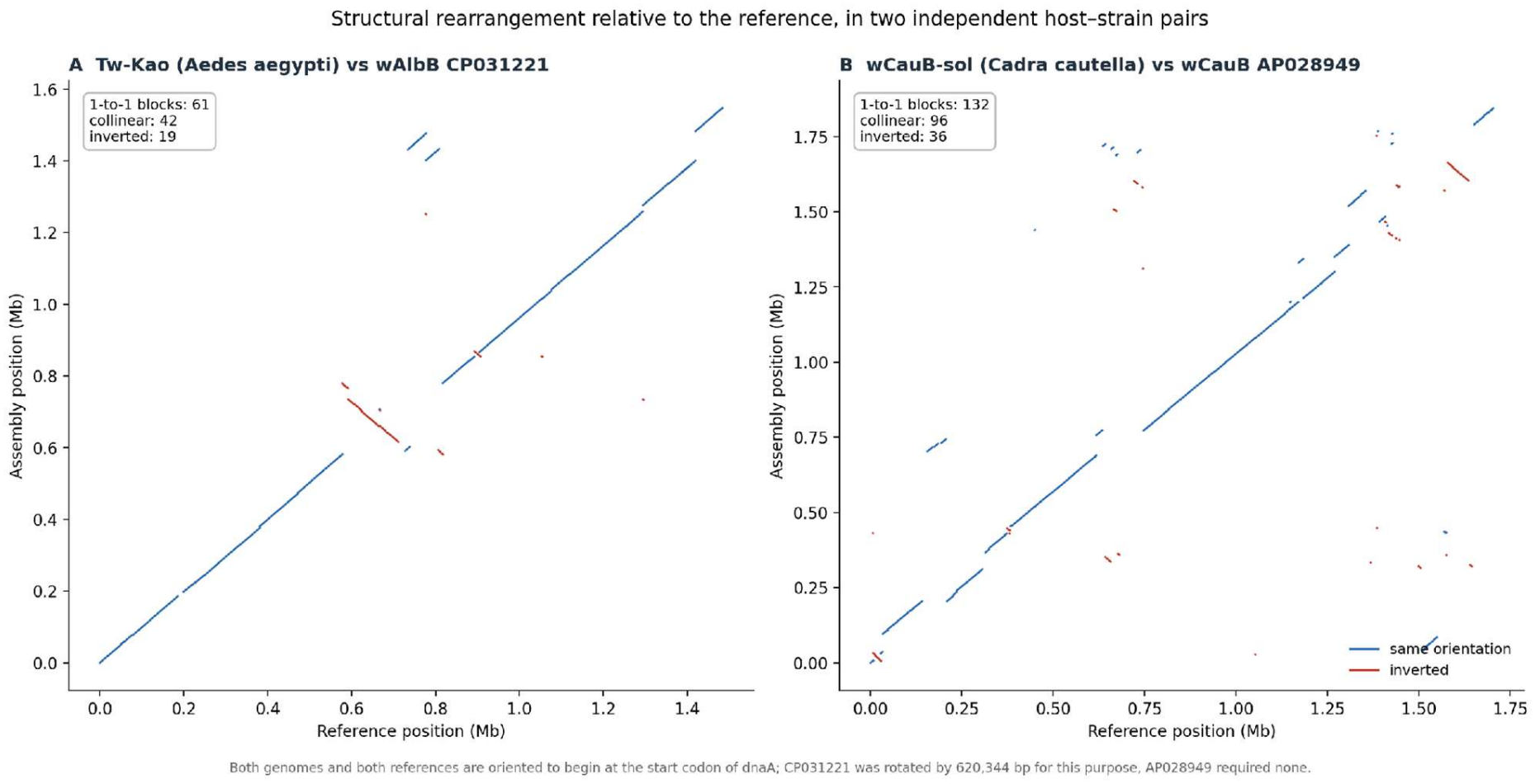
Structural rearrangement relative to the reference in two independent host–strain pairs. One-to-one alignment blocks are shown; blue segments share the same orientation, whereas red segments are inverted. **(A)** The Tw-Kao (*Ae. aegypti*) assembly aligned to CP031221.1. **(B)** The *w*CauB-sol (*C. cautella*) assembly aligned to AP028949.1. Both assemblies and references were oriented to begin at the start codon of *dnaA*; CP031221.1 was rotated by 620,344 bp, whereas AP028949.1 required no rotation.

### Results 4 Complete genome recovery from a naturally infected host despite greater divergence from the reference

To evaluate the applicability of this approach to another *Wolbachia* strain and insect host, we applied the same adaptive-sampling and assembly workflow to *w*CauB-sol from naturally infected *Cadra cautella*. The resulting assembly was resolved into a circular chromosome of 1,844,737 bp, with 99.5% complete BUSCO markers (Figure 3B). As in Tw-Kao, completing the chromosome required resolution of repeated regions using the assembly graph, read depth, and junction evidence (Supplementary Results SR1; Table S4).

The reference genome used for adaptive sampling of *w*CauB-sol (AP028949.1) was derived from a *C. cautella* population in Japan. The differences between *w*CauB-sol and its reference were more extensive than those between Tw-Kao and CP031221.1. The *w*CauB-sol chromosome contained 192,999 bp of sequence absent from its reference, accounting for 10.46% of the assembled chromosome, compared with 3.70% in Tw-Kao. Conversely, 87,975 bp of AP028949.1 had no corresponding sequence in the wCauB-sol assembly. Despite these differences in genome content, aligned regions retained 99.65% nucleotide identity. Comparison with the reference also revealed extensive structural rearrangements (Figure 4B). Thus, complete genome recovery was achieved despite greater divergence from the adaptive-sampling reference in both genome content and structure.

### Results 5 Recovery of reference-absent genomic regions through adaptive sampling

To characterize reference-absent genomic regions and investigate how they were recovered by adaptive sampling, we focused on Tw-Kao, for which matched adaptive-sampling and shotgun data were available. PHASTEST identified three prophage regions, designated phages 1–3, spanning 14,887, 53,281, and 13,776 bp, respectively (Figure S5). Phages 2 and 3 contained sequences absent from CP031221.1, particularly near one end of phage 2. Phage 2 was identified as a WO prophage based on extensive protein-level similarity to the characterized WO phages WOCauB2 and WOCauB3, whereas the other two regions could not be classified as WO prophages. Reference-absent sequences overlapping predicted WO prophage regions were also identified in wCauB-sol (Figure 3B; Supplementary Results SR5).

Two putative *cifA*–*cifB* loci were identified in Tw-Kao, one adjacent to phage 2 and the other adjacent to phage 3. Both Tw-Kao and *w*CauB-sol contained a complete Type IV *cifA*–*cifB* pair (Tables S3 and S6; Supplementary Results SR5).

The two largest reference-absent segments, N1 and N2, differed in gene content. N1 was located within phage 2 and contained phage structural genes and IS66- and IS982-family transposases. N2 was located elsewhere in the chromosome and contained mainly hypothetical proteins, a DEAD/DEAH-box helicase, and a transposase pseudogene. Both segments showed locally reduced adaptive-sampling read depth (Figure 3A). In the dedicated assembly run, median read depths were 32× and 12× in N1 and N2, respectively, compared with a chromosome-wide median of 114×. Minimum read depths were 8× and 1×, respectively (Table S1). Neither overlapped repeat R or the junctions between the initial Flye contigs, indicating that the regions with reduced coverage were distinct from those responsible for the initial assembly fragmentation.

To investigate how adaptive sampling recovered these reference-absent regions, we examined MinKNOW decision records from the split-flow-cell run. The genomic positions at which DNA molecules entered the nanopores were inferred from the coordinates and orientations of read alignments. Among molecules overlapping N1 and N2, those entering within the respective segments had acceptance rates of only 4.6% (5/108) and 1.6% (3/191), compared with a chromosome-wide acceptance rate of 95.2% (Figure 5A). In contrast, molecules entering through reference-matching flanking sequences were accepted at rates of 84.6% for N1 and 100% for N2.

**Figure 5.**
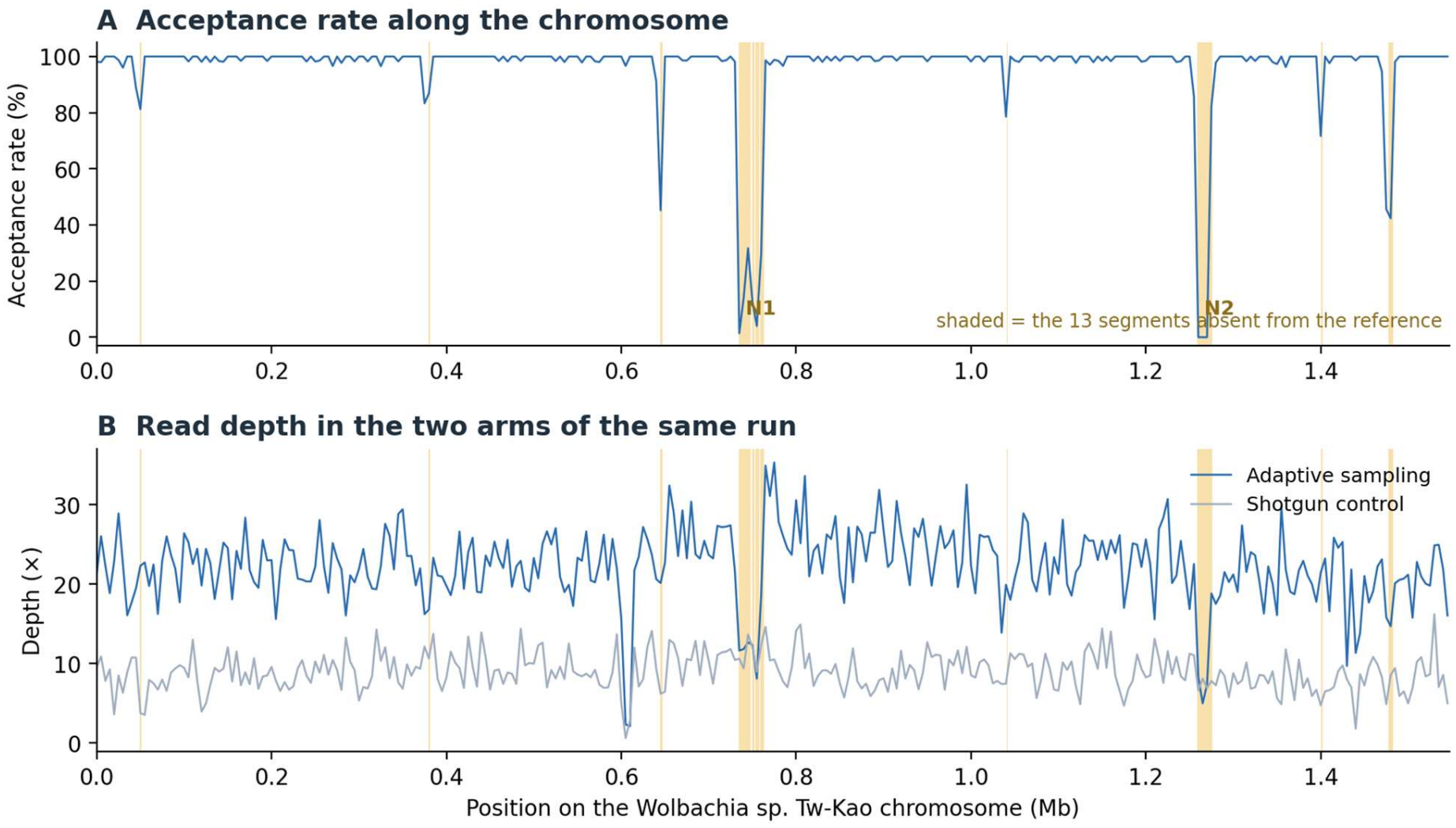
Recovery of reference-absent sequence by adaptive sampling. **(A)** Acceptance rate along the chromosome in 5 kb windows, calculated from the MinKNOW decision record; shading marks the 13 segments absent from CP031221.1, with N1 and N2 labeled. **(B)** Read depth across the same coordinates for the adaptive-sampling and shotgun arms.

Molecules entering outside the respective segments contributed 92.5% and 99.7% of the accepted-read coverage within N1 and N2, respectively (Table S7). Thus, most accepted-read coverage over these reference-absent regions came from molecules that entered through reference-matching flanks and extended into the absent sequences (Figure 5B). These acceptance and coverage measurements were obtained from the split-flow-cell run, whereas recovery of both segments in the completed chromosome was established using the dedicated assembly run.

## Discussion

Enrichment-mode adaptive sampling enabled the recovery of complete, circular *Wolbachia* chromosomes directly from whole-insect DNA in two distinct host–symbiont systems. Despite the predominance of host DNA in the samples, both genomes were reconstructed without prior isolation of the bacteria or targeted amplification. Importantly, the reconstructed chromosomes included genomic regions and structural arrangements not represented in their respective targeting references.

By rejecting non-target molecules early during sequencing, adaptive sampling allows nanopores to sample additional DNA molecules. Although removing the resulting short non-target reads can greatly increase the proportion of target sequence in the retained dataset, this increase in target proportion does not necessarily translate into a comparable increase in absolute target yield. Even a modest increase in absolute target yield may be important for genome recovery when target DNA is scarce. Our abundance simulations supported this notion, showing a greater relative advantage for adaptive sampling at low target abundance, whereas shotgun sequencing approached comparable genome recovery as abundance increased. Because these simulations assumed a constant acceptance rate, their results should be interpreted as model-dependent rather than as experimentally established abundance thresholds.

Beyond target yield, the length distribution of recovered reads influences their usefulness for genome assembly. Removing short reads increases the proportion of reads capable of spanning repetitive regions but may come at the cost of reduced sequencing depth. Our read-length simulations showed that additional depth could partly compensate for shorter reads, whereas experimental subsampling revealed diminishing improvements in assembly contiguity beyond approximately 30× target depth. These findings suggest that, once sufficient target coverage has been achieved, obtaining longer reads may be more beneficial than simply increasing sequencing depth, particularly for genomes containing repetitive regions.

Completing both *Wolbachia* chromosomes required resolving repetitive regions that interrupted the initial assemblies. Read depth provided evidence for repeat copy number, while sequence differences between repeat copies and junction-spanning reads helped establish their arrangement. Although adaptive sampling relied on reference genomes for target selection, the chromosome structures were reconstructed from the sequencing data independently of these references. In repetitive regions, read alignments alone may be insufficient to establish chromosome structure, underscoring the importance of integrating evidence from repeat depth and flanking sequences. Nevertheless, for one junction in *w*CauB-sol, all supporting alignments were concentrated within a single 200-bp start-position bin, limiting the evidence for independent molecules spanning the junction (Table S4).

Differences between the reconstructed Tw-Kao chromosome and its targeting reference included both structural rearrangements and reference-absent sequences, which have distinct implications for adaptive sampling. Because adaptive sampling evaluates local sequence rather than chromosome-wide gene order, rearranged regions may remain recognizable when their sequences are represented in the reference. Consistent with this expectation, we detected no significant deviations in sequencing depth around rearrangement breakpoints in Tw-Kao (Supplementary Results SR2; Figure S2). In contrast, molecules whose initial sequences are absent from the reference are less likely to be accepted. Analysis of the split-flow-cell data showed that most accepted-read coverage across N1 and N2 originated from molecules entering through reference-matching flanks and extending into adjacent reference-absent regions. Thus, direct recognition of every region of the target genome is not necessarily required for its recovery by adaptive sampling. A previous evaluation found that adaptive sampling introduced no additional regional coverage bias relative to standard nanopore sequencing (19). However, that study did not examine regions absent from the targeting reference, which showed markedly reduced sequencing depth in our analysis of Tw-Kao. These findings suggest that even an imperfectly matched reference genome may enable complete genome recovery, with long reads helping to overcome limitations imposed by reference-based molecule selection.

Recovering sequences absent from the targeting reference is particularly valuable for characterizing genomic variation among closely related *Wolbachia* strains. Structural variation among *Wolbachia* strains has been associated with insertion sequences and WO prophages, which can contribute to differences in genome organization (5, 9, 21, 22, 23). In Tw-Kao, one of the largest reference-absent regions was located within a predicted WO prophage and contained phage structural genes and transposases. Reference-absent sequences overlapping WO prophage regions were also recovered in *w*CauB-sol (Supplementary Results SR5). The completed chromosomes also allowed us to characterize the genomic context of putative cytoplasmic incompatibility factor genes, including a complete Type IV *cifA*–*cifB* pair in each strain (Supplementary Results SR5). However, the functional contributions of these genes to cytoplasmic incompatibility were not examined in this study. These observations illustrate the importance of recovering complete symbiont genomes, rather than limiting genomic characterization to sequences shared with existing references.

The successful recovery of *w*CauB-sol from naturally infected *Cadra cautella* further supports the applicability of this approach beyond the transinfected mosquito line. Despite high nucleotide identity across aligned regions, *w*CauB-sol exhibited substantial differences in genome content and organization relative to its targeting reference. Its successful recovery suggests that high sequence similarity in shared genomic regions may be more important for adaptive sampling than overall similarity in genome content or organization. However, both targeting references shared high nucleotide sequence identity with the recovered genomes in aligned regions, and the extent of nucleotide sequence divergence that can be tolerated during adaptive sampling remains to be established.

The present study evaluated two host–symbiont systems using previously characterized *Wolbachia* genomes as adaptive-sampling references. The performance of this approach across a broader range of target abundances and degrees of reference divergence remains to be established, and comparisons with alternative enrichment strategies were beyond the scope of this work. Although the split-flow-cell comparison was not independently replicated, both sequencing conditions sampled the same library simultaneously, minimizing confounding effects associated with run order and pore decline in sequential comparisons (19). By combining reference-guided enrichment with read-supported genome reconstruction, adaptive sampling can enable the recovery of genomic regions and chromosome structures that are not fully represented in the targeting reference. This approach may broaden access to the genomes of obligate intracellular symbionts, allowing their genomic diversity to be explored directly from host material without prior bacterial isolation or targeted amplification.

## Materials and Methods

### 1. Insect material and DNA extraction

#### 1.1 Tw-Kao: wAlbB-Tw-Kao in *Aedes aegypti*

*Wolbachia* strain wAlbB-Tw-Kao was studied in an *Aedes aegypti* line transinfected with wAlbB from *Ae. albopictus* collected in Kaohsiung, Taiwan. The line was established and characterized by Yu et al. (12). Infection with wAlbB and the absence of wAlbA were confirmed by strain-specific PCR and a SYBR Green quantitative PCR assay targeting the wAlbB *cinA* gene. Total DNA was extracted from pooled adult mosquitoes using approximately 50 mg of tissue and the DNeasy Blood & Tissue Kit (Qiagen, Hilden, Germany), with brief sonication before enzymatic lysis to obtain sufficient DNA for sequencing. DNA was quantified with a Qubit fluorometer (Thermo Fisher Scientific). Rearing conditions are described in Supplementary Methods SM1. Colony females were blood-fed with defibrinated, pathogen-free mouse blood purchased from BioLASCO Taiwan through an artificial membrane feeding system; no live vertebrate animals were used. The use of mouse blood was approved by the Institutional Animal Care and Use Committee of the National Health Research Institutes (NHRI-IACUC-107054-A) (12).

#### 1.2 wCauB-sol in *Cadra cautella*

*Wolbachia* strain wCauB-sol was obtained from a naturally infected *Cadra cautella* feeder colony maintained at National Chung Hsing University and originating from a district agricultural research station in Miaoli, Taiwan. Wild individuals are introduced when the colony declines, approximately every three to four years, most recently two to three years before sampling. The colony has never been treated with antibiotics.

Previously studied *C. cautella* populations carry both wCauA and wCauB (24). Shotgun sequencing, adaptive sampling and quantitative PCR indicated that wCauB dominated the present colony. Quantitative PCR yielded cycle thresholds of 16 for wCauB and 36 for wCauA, the latter close to the detection limit. The sequenced strain was designated wCauB-sol. DNA was extracted from six pooled adult females collected in May 2026 using the DNeasy Blood & Tissue Kit and stored in double-distilled water at 4 °C.

### 2. Nanopore sequencing and adaptive sampling

#### 2.1 Split-flow-cell comparison

Adaptive sampling and shotgun sequencing were performed simultaneously on a single flow cell using the same Tw-Kao DNA library. Channels 1–256 were assigned to MinKNOW (25) enrichment mode targeting the *Ae. albopictus* wAlbB reference CP031221.1, and channels 257–512 to shotgun sequencing (Table 1). No between-run normalization was applied.

**Table 1.** Sequencing runs.

|  | Split-flow-cell comparison (Tw-Kao) | Dedicated run (Tw-Kao) | Dedicated run (wCauB-sol) |
|---|---|---|---|
| Purpose | Adaptive sampling vs shotgun; decision records | Chromosome assembly | Chromosome assembly |
| Library kit | SQK-LSK114 | SQK-NBD114.24; one library from a single DNA extraction, split across barcodes 19–22 within the run | SQK-LSK114 |
| Flow cell | FLO-MIN114 (R10.4.1) | FLO-MIN114 (R10.4.1) | FLO-MIN114 (R10.4.1) |
| Device | MinION Mk1B | Same MinION Mk1B | MinION Mk1B |
| MinKNOW | v24.11.8 (Core v6.2.6) | v24.11.8 (Core v6.2.6) | v25.05.12 (Core v6.5.13) |
| Acquisition | 2025-07-03 12:03:05 to 2025-07-04 00:12:04 (UTC+8); 12.15 h | 2025-03-21 to 2025-03-24 (UTC) | 2026-05-21 to 2026-05-23 (UTC); 56 h 31 min |
| Channels | 1–256 adaptive sampling, 257–512 shotgun; 246 and 243 active | Whole flow cell, no control channels | Whole flow cell, no control channels |
| Adaptive-sampling target | CP031221.1 | CP031221.1 | NZ_AP028948 (*w*CauA) and NZ_AP028949 (*w*CauB) |
| Output | Reported in Results 1 | **2.95 Gb; 2,917,865 reads; mean 1,012 bp, N50 2,958 bp** | **24.95 Gb; 51.34 M passing reads** |
| Notes | Same library in both arms | “Basecall only target reads” enabled | — |

#### 2.2 Runs used for genome assembly

Each chromosome was assembled from a separate, dedicated adaptive-sampling run using the whole flow cell without shotgun control channels (Table 1). For the Tw-Kao run, DNA from the same extraction used for the split-flow-cell comparison was barcoded, and reads were pooled across barcodes. The run used MinKNOW’s “basecall only target reads” option. These reads were previously reported in a different assembly (12); adaptive-sampling behavior and read composition were assessed separately using the split-flow-cell run. For the wCauB-sol run, the targeting reference included both wCauA and wCauB from *C. cautella* (26).

#### 2.3 Basecalling

Experimental reads used for analysis were basecalled with Dorado (27) in super-high-accuracy mode; Tw-Kao signals were re-basecalled after sequencing (Table 2).

**Table 2.** Software and parameters.

| Step | Software (version) | Key parameters |
|---|---|---|
| Basecalling | Dorado; Tw-Kao: v0.9.6†; wCauB-sol: v0.9.6† | Super-high-accuracy model dna_r10.4.1_e8.2_400bps_sup@v4.3.0 (Tw-Kao) and dna_r10.4.1_e8.2_400bps_sup@v5.0.0 (wCauB-sol) |
| Adapter and barcode trimming | Porechop_ABI v0.5.0 | Default |
| Taxonomic assignment | Kraken2 v2.1.2 | Standard database (2023-06-04); bases counted at genus level; host assignments supplemented by alignment of unclassified reads to AaegL5.0 (Methods 3) |
| Read alignment | minimap2 2.28-r1209 | -x map-ont; MAPQ ≥20 for target-depth and target-yield analyses; supplementary host assignment used any reported alignment (Methods 3) |
| Genome assembly | Flye v2.9.6 | --nano-hq; --genome-size 1.5m (Tw-Kao); --genome-size 1.8m, minimum overlap 5,000 bp (wCauB-sol) |
| Repeat self-alignment | MUMmer v4.0.1 (nucmer) | --maxmatch --nosimplify -l 200 -c 1000 |
| Whole-genome comparison | MUMmer v4.0.1 | nucmer --maxmatch --nosimplify; show-coords -rTH; dnadiff |
| Completeness | BUSCO v5.8.2 | rickettsiales_odb10 (n = 364) |
| Contamination | CheckM v1.2.3 | Default; run within NCBI PGAP (build 2024-07-18.build7555) |
| Assembly evaluation | QUAST v5.3.0 | Against GCA_056314365.1 (1,539,002 bp) |
| Gene annotation (Tw-Kao) | NCBI PGAP | Build 2024-07-18.build7555 |
| Gene prediction (wCauB-sol) | Prodigal v2.6.3 | Default |
| tRNA prediction (wCauB-sol) | ARAGORN v1.2.38 | Default |
| Protein comparison | BLAST+ 2.12.0 (BLASTP) | -evalue 1e-5; query coverage ≥ 50% |
| Prophage prediction | PHASTEST | Job ZZ_807eaf1e73; PGAP GenBank record as input |
| Signal-level simulation | squigulator v0.4.0 | -x dna-r10-min; fixed seed |
| Signal format conversion | slow5tools v1.1.0† | Default |
| Simulation basecalling | Dorado v0.9.6† | dna_r10.4.1_e8.2_400bps_hac@v5.0.0 |
| Assembly of simulated and subsampled reads | Flye v2.9.6 | --nano-raw for signal-simulated reads; --nano-hq for experimental depth subsampling; minimum overlap 3,000 bp in both series |
| Read subsampling | SeqKit v2.13.0† | Seed set to replicate number; nested read prefixes (Methods 8.2–8.3) |

† Current available versions are listed where the original run version was not retained; they do not identify the versions used to generate the reported results.

#### 2.4 Adaptive-sampling decision records

MinKNOW decision records from the split-flow-cell run were matched to read alignments against the completed chromosome. Pore-entry positions were inferred from the alignment start for forward-strand reads and the alignment end for reverse-strand reads. Reads overlapping a reference-absent segment by at least one aligned base were classified by whether their inferred entry position lay inside or outside the segment. Acceptance rates and accepted-read coverage were calculated separately for these classes (Supplementary Methods SM2).

### 3. Read processing and taxonomic assignment

Split-flow-cell reads were assigned to the adaptive-sampling or shotgun arm using the ch= field in their headers. Both arms were filtered to ≥1 kb for taxonomic composition and target-yield comparisons. *Wolbachia* abundance was estimated separately by Kraken2 (28) classification, counting bases assigned at genus level, and by minimap2 (29) alignment to CP031221.1. Reads left unclassified by Kraken2 were aligned to the *Aedes aegypti* reference genome AaegL5.0 (GCF_002204515.2) with minimap2; reads with a reported alignment were assigned to the host category. The alignment-based estimate of 0.49% calibrated the abundance model, whereas the Kraken2 estimate of 0.56% described taxonomic base composition. For Figure 1D, target yield was the summed length of reads with primary alignments to the completed Tw-Kao chromosome at MAPQ ≥20. A separate ≥5 kb threshold was used for assembly.

### 4. Genome assembly

#### 4.1 Read preprocessing

Reads were filtered to ≥5 kb before assembly. For Tw-Kao reads, adapters and native barcodes were removed with Porechop_ABI (30), which split reads containing internal adapters. For wCauB-sol, reads were not trimmed because detected adapter and barcode content was below 2%.

#### 4.2 Assembly

Both genomes were assembled with Flye (31) without subsampling or selection among candidate assemblies (Table 2). For Tw-Kao, contigs aligning to multiple locations in the *Ae. aegypti* genome but not to a *Wolbachia* reference were removed as host-derived high-copy repeats.

#### 4.3 Repeat resolution and contig ordering

Chromosome paths were determined from assembly graphs, repeat depth and junction-spanning reads. R denotes the repeat, and U1 and U2 denote the contig portions outside their respective copies of R; these portions may contain other repeated elements. For Tw-Kao, R was identified by nucmer (32) self-alignment (-l 200 -c 1000), and depth was assessed separately over collapsed and doubly represented portions. For wCauB-sol, redundant partial repeat representations were reduced to a single representation before junction support was assessed (Supplementary Methods SM3).

#### 4.4 Origin and completeness

Both chromosomes were rotated to begin at the *dnaA* start codon on the forward strand. Completeness was assessed with BUSCO (33) and, for Tw-Kao, also with CheckM (34).

### 5. Junction evidence and chromosome validation

Long reads were aligned to the original Flye contigs to evaluate connections required for chromosome finishing. For contig-end joins, supporting alignment-segment pairs were identified from reads aligning near the relevant contig ends, with at least 1 kb of aligned sequence on each flank and no more than 2 kb of unaligned sequence separating the segments. Mapping quality was evaluated on both flanks, with MAPQ ≥20 required for stringent two-flank support. For wCauB-sol, supporting alignment-segment pairs were additionally grouped into 200-bp alignment-start bins to summarize their positional distribution. These bins were not interpreted as counts of independent biological molecules.

In Tw-Kao, the two contig-end connections were evaluated separately from an internal repeat continuation at the 3’ end of contig_2. For the latter, terminal sequences extending beyond the contig boundary were extracted and aligned to the original Flye contigs to assess their correspondence to the expected repeat-continuation region. This position was distinct from the U2–R boundary, which was already continuous within contig_2.

The completed Tw-Kao chromosome was further validated by mapping the assembly-input reads to the reconstructed sequence. Supporting reads were required to span each unique–repeat boundary with at least 1 kb of aligned bases on both sides, MAPQ ≥20, and no large junction-associated indels. Distinct read IDs were counted once per boundary. Detailed alignment and filtering criteria are provided in Supplementary Methods SM3.

### 6. Comparative genomics

Whole-genome comparisons used MUMmer with --maxmatch --nosimplify to retain repeat matches. Both members of each genome pair were oriented to begin at *dnaA*: CP031221.1 was rotated by 620,344 bp, whereas AP028949.1 required no rotation. Nucleotide identity was taken from the one-to-one AvgIdentity output of dnadiff, and structural counts from its [REF] column. Whole-genome unaligned-base summaries were taken from dnadiff. For displayed reference-absent intervals and the wCauB-sol prophage-overlap calculation, query-coordinate intervals from many-to-many alignments were merged, and gaps of at least 1 kb were retained; these interval totals are distinct from the dnadiff summary.

Rearrangement breakpoints were defined as the ends of one-to-one alignment blocks, merging positions less than 2 kb apart. Their association with read depth was assessed against random positions using 20,000 permutations (Supplementary Methods SM3; Figure S2).

### 7. Annotation

#### 7.1 Gene prediction

Tw-Kao was annotated with NCBI PGAP (35). For wCauB-sol, coding sequences were predicted with Prodigal (36) and tRNAs with ARAGORN (37); the three rRNA genes were located by alignment to their Tw-Kao counterparts.

#### 7.2 Prophage regions

Tw-Kao prophage regions were predicted with PHASTEST (38) using the PGAP GenBank record. Two overlapping predictions were merged, leaving three regions.

An independent protein-homology procedure was applied to both systems. Predicted protein sequences were compared by BLASTP (39) with proteins from the characterized WO phages WOCauB2 and WOCauB3. Regions were defined by the density of hits along the chromosome, independently of PHASTEST boundaries. A region was classified as a WO prophage only if it contained at least three phage structural proteins, including capsid, portal, tail, terminase or baseplate proteins (Supplementary Methods SM4).

#### 7.3 *cif* loci

*cif* loci were identified by BLASTP comparison of predicted proteins against published Cif sequences. In Tw-Kao, these included genes annotated by PGAP as hypothetical proteins. Type assignments used the wPip Type I and Type IV representatives reported by Morrow and Riegler (40). Protein lengths and alignment coverage were evaluated against the corresponding reference type. Loci with low similarity to both types remained untyped; Types II, III and V were not included in the comparison.

### 8. Simulation and modeling

#### 8.1 Abundance model

The abundance model was calibrated against the paired 12.15 h split-flow-cell comparison, using the shotgun alignment-based *Wolbachia* abundance of 0.49%. Depth estimates used reads ≥5 kb to match the assembly-input threshold, with per-arm yields doubled to represent a whole flow cell. Shotgun target quantities were based on the measured shotgun arm, whereas adaptive-sampling quantities used the retention estimate from the dedicated run. Shotgun yield was assumed to scale linearly with abundance, and adaptive-sampling acceptance probability was held constant at the measured value.

Read pools representing abundances of 0.1–5% were assembled with Flye and evaluated with QUAST (41) against the earlier two-contig Tw-Kao assembly reference (GCA_056314365.1; 1,539,002 bp). The pool used to simulate shotgun sequencing was drawn from the dedicated adaptive-sampling run and was therefore biased towards longer target molecules rather than representing an unselected shotgun molecule-length distribution. Simultaneously matching the intended host-to-target ratio and target depth would have required approximately 460 Mb of host sequence, whereas only 328 Mb was available. Two shotgun conditions were therefore modeled: one preserved the host-to-target ratio with target depth at 71% of the intended value, and the other preserved target depth with the host-to-target ratio at 71% of the intended value. The shaded band in Figure 2A spans the resulting recovery estimates. The shotgun series used a single random seed without replicates. Genome fraction was not reported for conditions in which no *Wolbachia* contigs were assembled.

#### 8.2 Read-length simulation

Read length was varied independently of depth by simulating at the signal level. squigulator (42) generated raw nanopore current signals from the two initial Tw-Kao *Wolbachia* contigs as linear templates, at a series of fixed mean read lengths; slow5tools (43) converted the signal files to the format read by the basecaller, and Dorado basecalled them in high-accuracy mode. Simulating signals rather than cutting the reference into fragments reproduces the error characteristics of basecalled reads. Because these reads are of lower accuracy than the super-high-accuracy reads used for the genome assemblies, the simulated pools were assembled with Flye in --nano-raw mode rather than --nano-hq; the simulation therefore provides a lower bound on achievable contiguity. Reads were subsampled to matched depths with seqkit (44), using the replicate number as the random seed and taking nested prefixes so that lower depths are subsets of higher ones. Five replicates per condition.

#### 8.3 Depth series on experimental reads

Experimental *Wolbachia* reads from the dedicated run, filtered to ≥5 kb, were subsampled with seqkit by the same nested procedure, three replicates per depth; nominal depth used the 1,539,002 bp assembly reference. These reads were basecalled in super-high-accuracy mode and were therefore assembled with --nano-hq, as for the completed genomes. Minimum overlap was fixed at 3,000 bp, as in the read-length simulation, so that the two series are comparable.

#### 8.4 Read-length filtering series

Experimental reads were filtered at different minimum lengths, trimmed and assembled (Supplementary Results SR3; Table S5). Retained target and host coverage were quantified by alignment to the completed *Wolbachia* chromosome and the *Ae. aegypti* genome, respectively.

## Data availability

The genome assemblies of *Wolbachia* strains Tw-Kao and wCauB-sol have been deposited in DDBJ/ENA/GenBank under accession numbers JBWDTH000000000 and JCERSA000000000, respectively. Raw nanopore reads from the Tw-Kao split-flow-cell comparison and dedicated adaptive-sampling run have been deposited in the NCBI Sequence Read Archive under accession numbers SRR37737917 and SRR37737918, respectively. The custom repeat_join tool for repeat-aware sequence joining, junction-evidence summaries and marker-based rotation is available at https://github.com/daylight-afk/repeat-join (commit 9b156cb63c92821cdfd654aa303c312b9c81f2ca).

## Acknowledgments

This research received no specific grant from any funding agency in the public, commercial, or not-for-profit sectors. The authors declare no conflict of interest.

